# Layer-specific origins of alpha oscillations in macaque inferior temporal cortex informed by oscillatory phase

**DOI:** 10.64898/2026.12.02.770917

**Authors:** Renée Hartig, Yoshinao Kajikawa

## Abstract

Neuronal oscillations are widely used to infer the coordination of activity across cortical circuits. Alpha oscillations (8-12 Hz) have been implicated in attention, inhibition and thalamocortical gating, yet their laminar origins remain unclear because most intracortical analyses rely on envelope amplitude, which discards polarity and phase information. While envelope-based approaches have placed alpha generators in deep layers or across broad cortical depths, these measures cannot resolve the polarity reversals intrinsic to dipolar current flow. Here, we applied phase-preserving analysis of field potentials (FP) and current source density (CSD) to laminar recordings from the inferior temporal cortex of awake macaques. Although alpha-band FP envelope amplitude was largest in infragranular layers, alpha-band CSD revealed discretely localized dipolar generators in supragranular layers 2/3, flanked by two counter-phasic FP regions. Volume-conductor modeling confirmed that this local supragranular CSD accounted for the counter-phasic FP pattern, whereas the deep-layer FP amplitude enhancement likely reflects non-local contributions. By preserving polarity and phase, these analyses improve the laminar specificity of source localization, refining the microcircuit origins of inferior temporal alpha rhythms and providing a generalizable framework for mapping dipolar generators across frequency bands.

## Introduction

Neural oscillations measured in field potentials (FP), electrocorticography (ECoG) and electroencephalography (EEG) are widely used to infer the coordination of neuronal activity across mesoscale circuits and behavioral states^1,2^. Among these rhythms, alpha-band activity (8-12 Hz) has been linked to attention, sensory gating, and working memory^3–5^. Despite extensive study, the laminar origins of alpha in association cortices remain unresolved with respect to phase and polarity. Most intracortical oscillation analyses rely on envelope amplitude^6,7^ and its spatial distribution to infer the location of neuronal generators^8–10^. As a result, envelope-based approaches have suggested alpha generators extending vertically across most cortical depths^11^ or concentrated in deep layers 5/6^12^, even though such interpretations cannot be validated without polarity-preserving information due to the phase reversals intrinsic to dipolar current flow.

In contrast, polarity- and phase-preserving analyses, well established in scalp-recorded event-related potentials (ERPs)^13,14^, more accurately capture the bidirectional currents that define neuronal sources^1,15–17^. The divergence between envelope-based and polarity-preserving topographies raises a fundamental question: how would the laminar architecture of alpha generators appear if intracortical analyses retained the raw features that define dipoles?

To address this question, we extracted alpha-band activity from macaque inferior temporal cortex and applied phase-resolved analyses of FP and current source density (CSD) across supragranular (Sg), granular (Gr) and infragranular (Ig) layers. By preserving polarity and phase, we aimed to address a long-standing ambiguity in the microcircuit origins of alpha rhythms in association cortex. This approach provides a more physiologically grounded framework for interpreting oscillatory generators in the brain^18^.

## Results

Three rhesus macaque monkeys were trained to perform an audiovisual task while laminar recordings were collected from the inferior temporal cortex, in the lower bank of the superior temporal sulcus (STS; see Supplementary Fig. 1; behavioral paradigm previously described in Kajikawa et al. (2017)^19^). Here, analyses focused on the periods immediately before and after the onset of the first static image in each trial, which was preceded by a stimulus-free baseline (see Methods). Layer-specific cortical activity was evident in the spatiotemporal profiles of the visual FP, which reflect volume-conducted potentials, and the CSD, which localizes transmembrane current flow (Fig. 1a-c). Unlike CSD, however, FP do not index local current flow but reflect the integrated activity of currents within a broader volume of tissue^17,20,21^.

**Fig. 1.**
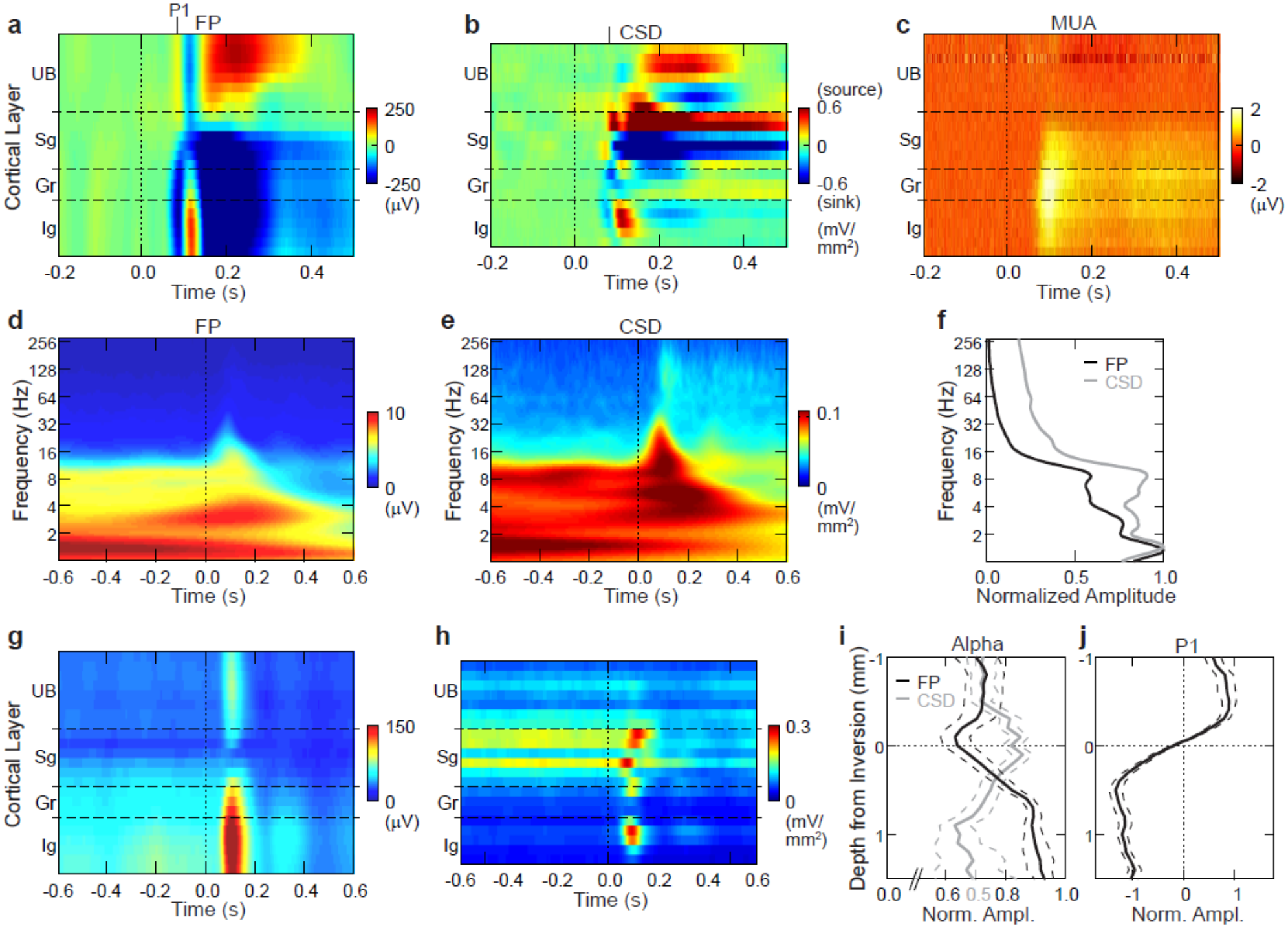
Laminar profiles of alpha band activity. (**a**) Spatiotemporal profile of visual field potential (FP) at a representative site (average of *n* = 198 trials). The first positive peak (P1) occurred at 82 ms post static image onset (black line labeled P1; mean ± SD: 83.6 ± 10.8 ms across all macaques, *n* = 30 recording sites). The visual stimulus was presented at timepoint 0 (vertical dotted line). Red and blue denote positive and negative potentials, respectively; the positive P1 in Sg layers reverses to a negative peak on the channels below the P1 inversion. (**b**) Spatiotemporal profile of visual current source density (CSD). Blue and red represent current sinks and sources, respectively, as labeled on the color bar. The black line marks the P1 peak time, as in (**a**); the Sg source-sink pair flanks the P1 inversion and the earlier Gr sink lies just below it. (**c**) Spatiotemporal profile of visual multi-unit activity (MUA). In **a-c**, horizontal dashed lines indicate the borders between cortical layers (Sg: supragranular, Gr: granular, Ig: infragranular) and the upper bank of the STS (UB). (**d**) Representative wavelet-transformed (WT) FP in the Sg current sink. (**e**) WT-CSD for the same channel. (**f**) Amplitude spectra of FP and CSD averaged from −400 to −100 ms. Frequency axes in (**d-f**) are logarithmic, reflecting the 0.1-octave spacing of the wavelet decomposition; equivalent Fourier-based results on a linear frequency axis are shown in Supplementary Fig. 2. (**g**) Spatiotemporal profile of alpha-FP envelope amplitude. (**h**) Spatiotemporal profile of alpha-CSD envelope amplitude. (**i**) Group-level mean laminar distribution of FP and CSD alpha band envelope amplitude averaged from −400 to −100 ms. (**j**) The corresponding P1 amplitude plotted across all sites (*n* = 30). Mean curves in panels (**i**) and (**j**) were derived after aligning each site to the depth of the P1 inversion in the Sg layer; dashed lines indicate 95% confidence bands of the mean (*n* = 30 sites; 1,000 bootstrap resamples).

Following visual stimulus onset, peak FP components appeared on all channels, starting with the first positive peak (P1; red, labeled at the top of Fig. 1a) in Sg layers and a timing-matched negative peak (blue) on the channels below (Fig. 1a).

We refer to the depth of this polarity reversal as the P1 inversion. The corresponding CSD revealed a prominent Sg current source (red) above a current sink (blue) flanking this inversion, along with an earlier Gr sink (blue) just below (Fig. 1b; sink and source poles are labeled on the color bar). High-amplitude multi-unit activity (MUA) responses, reflecting local spiking activity, were strongest below the P1 inversion (Fig. 1c), aligning with the Gr sink observed in the CSD.

To reveal the spectrotemporal signal components underlying the pre-stimulus activity and initial static image presentation, visual FP and CSD responses were analyzed using the complex Morlet wavelet transform (WT; Fig. 1d-e). Broadband peaks reflected visual onset responses. Prior to these peaks, the spectra were dominated by frequencies below 20 Hz (Fig. 1f). Both FP and CSD exhibited distinct spectral peaks within the alpha band (8-12 Hz). Equivalent spectral profiles, including the alpha-band peaks, were obtained with a Fourier-based short-time Fourier transform (STFT) plotted on a linear frequency axis (Supplementary Fig. 2), indicating that these features do not depend on the choice of time-frequency decomposition. A recent study of spectrolaminar profiles reported greater FP alpha power in deep cortical layers 5 and 6 compared to superficial layers 2/3^12^. Our data confirm this FP pattern with both wavelet- and Fourier-based analyses (Supplementary Fig. 3).

To characterize the spatial pattern of alpha oscillations, we extracted the alpha-band components using wavelet transforms and computed their analytic representations (alpha-FP and alpha-CSD) across all channels. This approach enabled phase-resolved mapping of oscillatory sources^18,22^ (Fig. 2). The spatiotemporal profile of the alpha-FP envelope amplitude is pronounced in deep Ig layers, reflecting ongoing alpha oscillations before stimulus onset and a larger stimulus-related increase during visual stimulus presentation (Fig. 1g). In contrast, clustered components of ongoing alpha-CSD appear in Sg layers before stimulus onset (Fig. 1h and Supplementary Fig. 3c).

**Fig. 2.**
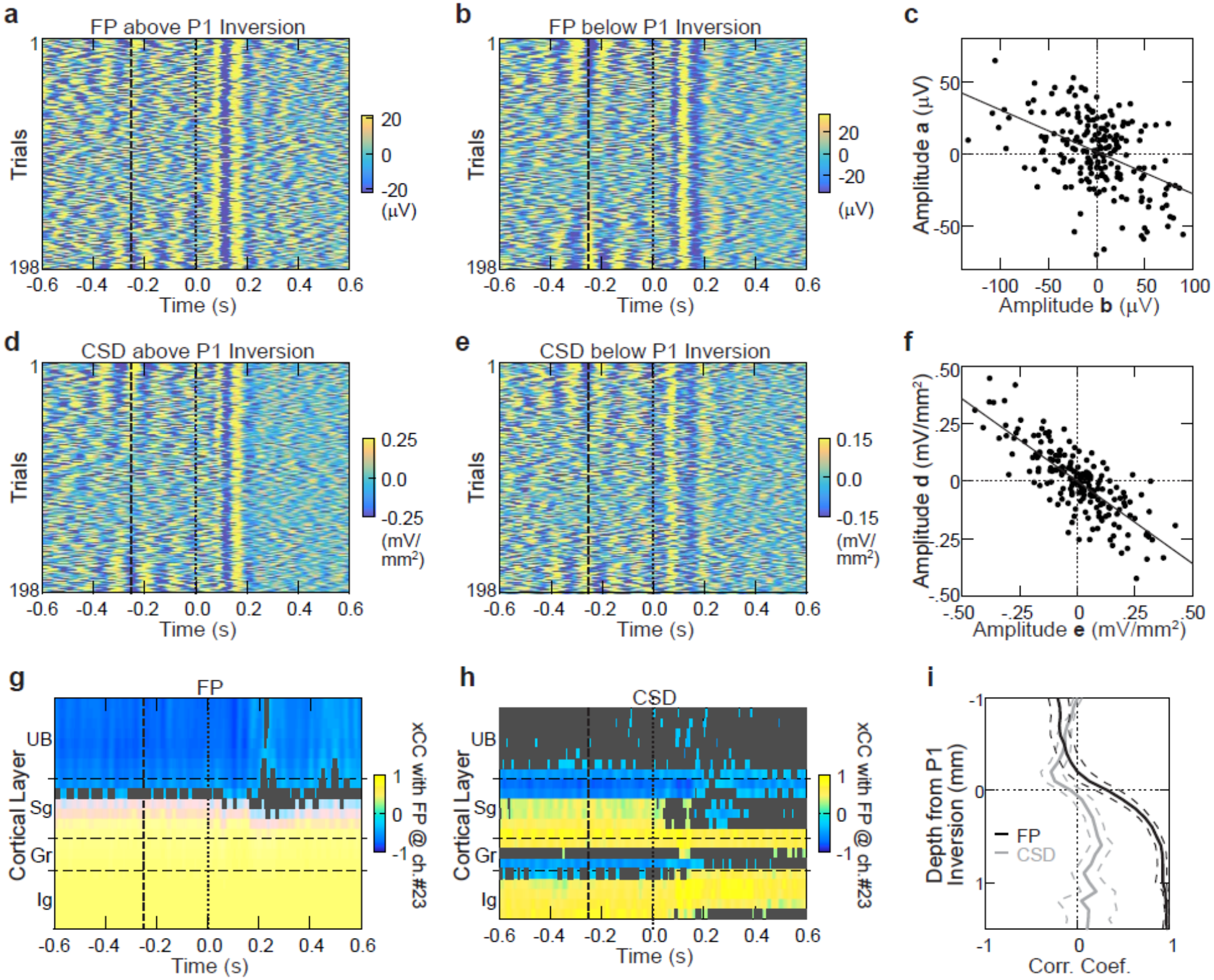
Trial-wise phase relationship of alpha band across cortical layers. **a-b**. The extracted alpha-FP signal amplitude (real domain) for a channel with the largest envelope amplitude (**a**) above and (**b)** below the P1 inversion (same 198 trials as Fig. 1a-h). Trials are sorted by the signal amplitude shown in (**b**) at −250 ms (vertical dashed lines) prior to the stimulus onset. **c**. Scatterplot of the alpha-FP signal amplitude at −250 ms shown in (**a**) and (**b**). The correlation coefficient is −0.46 (Pearson’s correlation, *n* = 198, *p* = 8.5×10^−12^). **d**. Extracted alpha-CSD signal amplitude above the P1 inversion (channel 8). **e**. Same as (**d**) for a representative channel below the P1 inversion (channel 11). (**d**-**e**) Trials sorted according to those in (**a**-**b**). **f**. Scatterplot of the alpha-CSD signal amplitude at −250 ms shown in (**d**) and (**e**). The correlation coefficient is −0.80 (Pearson’s correlation, *n* = 198, *p* = 2.7×10^−45^). **g**. Spatiotemporal profile of cross-correlation coefficients (xCC) relative to the alpha-FP signal amplitude at the deepest channel (23^rd^) with the highest absolute amplitude of alpha-band activity. **h**. Spatiotemporal profile of xCC between alpha-FP signal amplitude at the deepest channel and alpha-CSD signal amplitude in all others. In (**g**) and (**h**), color bars indicate xCC values with the alpha-FP at channel 23 (labeled ‘xCC with FP@ch23’); gray indicates insignificant correlation points. **i**. Mean laminar distribution of xCC of alpha-FP and alpha-CSD signal amplitudes at all channels below the P1 inversion where the amplitude of alpha-FP is maximal, estimated from −400 ms to −100 ms relative to stimulus onset (*n* = 30).

The mean envelope amplitude of alpha-FP computed prior to stimulus onset revealed a local minimum at the Sg P1 inversion depth (Fig. 1i; the corresponding P1 amplitude profile is plotted alongside in Fig. 1j). Such a minimum is expected near the midpoint of a dipole, where potentials of opposite polarity cancel, and therefore points to a local current generator at this depth rather than to an absence of alpha activity. Alpha-FP envelope amplitude increased significantly in deep layers (*p* < 0.05, bootstrapping the difference of the mean; Fig. 1i), while alpha-CSD peaked near the inversion. Notably, the laminar distributions of alpha-band oscillations diverged between the FP and CSD envelope amplitudes.

Peaks in envelope amplitude topography are often considered to correspond to the localized source of FP signals^8–10,12^. Accordingly, the laminar profile of FP envelope amplitude suggests the generation of alpha band in the deep cortical layers. However, the associated current sources typically localize only to Sg layers. To address this apparent discrepancy, we examined how the spatial distribution of signal amplitude varies considering the phase and polarity of alpha oscillations.

Neural activity generates dipoles that produce electric fields with opposing polarities^23^. Mapping these fields reveals spatially distinct regions of positive and negative potential flanking the dipole midpoint. During oscillatory activity, these regions remain consistently counter-phasic (Supplementary Fig. 4). Consequently, CSD components located at the polarity-reversal boundary can indicate the position of the underlying oscillatory sources.

Figure 2a-b shows trial-wise alpha-FP signal amplitudes extracted from channels above and below the P1 inversion. Trials were sorted by alpha-FP signal amplitude at −250 ms, the midpoint of the pre-stimulus analysis window (−400 to −100 ms), to visualize the signal gradients. Opposing amplitude gradients are evident around −250 ms, with significant inverse correlations between channel pairs (Fig. 2c). Likewise, alpha-CSD amplitudes from channels adjacent to the P1 inversion (Fig. 2d-e), sorted by the same trial order, display mirrored gradients and significant inverse correlation (Fig. 2f), supporting their counter-phasic relationship. Because each row in Fig. 2a-b and 2d-e is a single trial, and alpha frequency varies over time and across trials, these panels demonstrate that the opposite polarity above and below the P1 inversion occurs on a trial-by-trial basis rather than merely emerging in the trial average.

To assess the spatiotemporal phase structure, cross-correlation coefficients (xCC) were computed between the alpha-FP at the peak-amplitude channel below the P1 inversion (channel 23 for the representative site in Fig. 2g-h), and the corresponding alpha-FP and alpha-CSD across all other channels. Interestingly, xCC profiles revealed that channels below the P1 inversion correlate positively with alpha-FP, while those channels above correlate negatively (Fig. 2g). These two counter-phasic regions were separated within the Sg layer. Alpha-CSD xCC profiles similarly showed polarity-reversed correlations around the P1 inversion consistent with the presence of dipoles (Fig. 2h). Although additional opposing correlations appear in deep layers, their small alpha-CSD envelope amplitudes (Fig. 1h) limited their contribution to the alpha-FP (Fig. 2g).

Mean laminar xCC distributions reinforce this pattern. Alpha-FP has positive and negative correlations below and above the P1 inversion, respectively (Fig. 2i). For alpha-CSD, correlations are weaker but still suggest a polarity inversion near the P1 inversion. These findings indicate that oscillatory dipoles generating alpha-FP signals reside in the Sg layers.

Next, we asked whether local alpha-CSD alone could account for the generation of alpha-FP. Figure 3b shows spatiotemporal profiles of alpha-CSD corresponding to the alpha-FP in Figure 3a. Using a volume conductor model^19^, we computed alpha-FP signals produced by the alpha-CSD. The model-derived alpha-FP reproduced key features, such as sensory responses followed by a decrease and rebound, with temporal dynamics resembling those of the original signal (Fig. 3c). However, the laminar envelope amplitude distributions differed. Although the model-derived alpha-FP showed some deep-layer amplitude (Fig. 3c), the deep-layer increase present in the original alpha-FP was absent from the mean model-derived distribution across sites (Fig. 3d), indicating that local alpha activity by itself was not sufficient to account for the deep-layer increase in alpha-FP. Thus, whereas alpha-FP near the P1 inversion is consistent with local Sg generators, the deep-layer alpha-FP amplitude is not reproduced by the local volume conductor model and likely requires external or distributed (non-local) contributions.

**Fig. 3.**
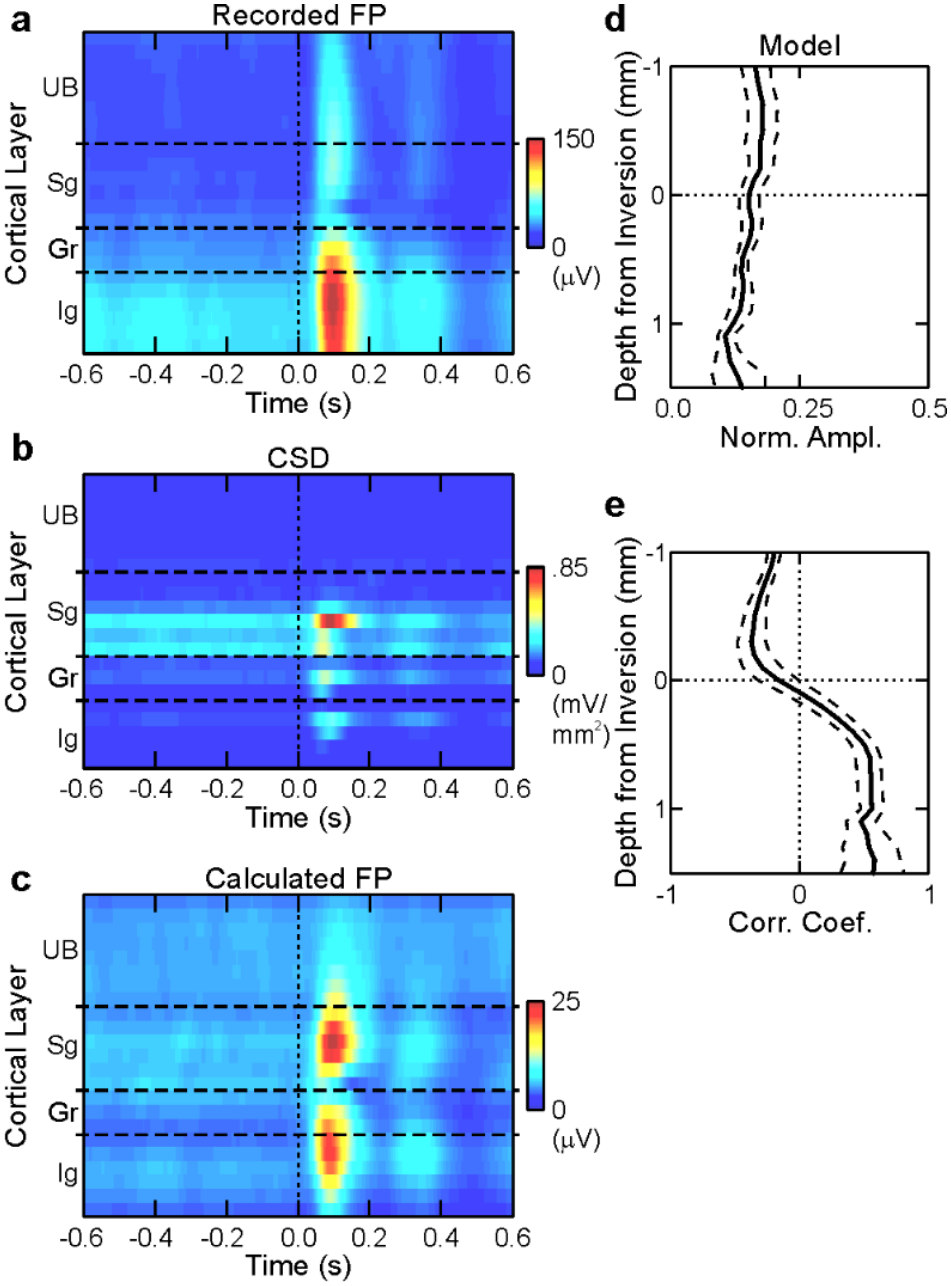
Local contributions to FP alpha band. **a** Spatiotemporal profile of alpha-FP envelope amplitude in an additional representative recording of inferior temporal cortex. **b**. Spatiotemporal profile of respective alpha-CSD envelope amplitude. **c**. Spatiotemporal profile of alpha-FP envelope amplitude calculated by volume conductor modeling applied to alpha-CSD in (**b**). **d**. Mean laminar distribution of normalized envelope amplitude of model-derived alpha-FP averaged from −400 to −100 ms prior to static image onset across sites (*n* = 30). In contrast to the recorded alpha-FP (Fig. 1i), the mean model-derived profile does not reproduce the deep-layer amplitude increase. **e**. Mean laminar distribution of xCC values calculated from alpha-FP in the −400 to −100 ms window using volume conductor modeling (*n* = 30), reproducing the counter-phasic regions flanking the P1 inversion seen in the recorded alpha-FP (Fig. 2i).

To further assess spatial characteristics, we calculated xCC of signal amplitude across channels for the model-derived alpha-FP. The mean laminar xCC distribution across sites revealed positive and negative correlations below and above the P1 inversion, respectively (Fig. 3e). This mimics the counter-phasic regions seen in the original alpha-FP (Fig. 2i). Together, these results suggest that oscillatory dipoles flanking the depth of P1 inversion in the Sg layer are the dominant local generators of alpha-band FP in the sampled region of macaque inferior temporal cortex, producing the characteristic dual counter-phase regions detectable in laminar recordings, whereas the deep-layer alpha-FP amplitude likely reflects non-local contributions.

## Discussion

Recent studies suggest that alpha oscillations generated across most cortical depths^11^ or in deep layers 5/6^12^ contribute to the amplification of alpha-band FP amplitude. However, to our knowledge, no electrophysiological recordings have revealed such vertically elongated CSD components underlying alpha oscillations^24,25^. Our identification of oscillatory CSD within the Sg layer supports the hypothesis that pyramidal neurons in layers 2/3 contribute prominently to alpha generation. In the present recordings, alpha-FP near the P1 inversion was accounted for by these local Sg generators, whereas the deep-layer alpha-FP amplitude was not reproduced by the local volume conductor model and therefore likely reflects non-local contributions rather than a local deep-layer generator.

These results agree with earlier laminar recordings from the lower bank of the STS in macaque IT, in which alpha current generators were found in Sg and Ig but not Gr layers, with the Sg generator acting as the primary local pacemaker; Granger causality analysis further indicated that Sg activity drove Ig activity at alpha frequencies^24^. In V2 and V4, by contrast, alpha generators were present in all layers, with an infragranular pacemaker^24^, suggesting that the laminar circuitry supporting alpha changes along the ventral visual hierarchy. The Ig generator in IT was classified as non-pacemaking^24^, and any such local Ig current is included in the CSD from which our volume conductor model was computed; because the model nonetheless failed to reproduce the deep-layer alpha-FP amplitude, a local Ig generator of this kind is unlikely to account for it. In humans, laminar recordings similarly identified layer 2/3 pyramidal neurons as the primary cortical alpha generators and showed that alpha propagates from higher- to lower-order areas and from cortex to the pulvinar, which the authors interpreted as short-range supragranular feedback^25^. Thalamocortical interactions may nonetheless shape the timing of these generators, as the pulvinar regulates alpha-band synchrony between V4 and TEO according to attentional demands^26^. Finally, because CSD reflects transmembrane currents rather than the location of cell bodies, the Sg dipoles could arise from layer 2/3 pyramidal neurons or from the apical dendrites of deeper pyramidal neurons extending into superficial layers^16,17^.

These findings can be situated within the broader laminar literature on visual cortex. In early and intermediate visual areas (V1/V2, V4), spectrolaminar motifs of FP power show characteristic deep-versus-superficial gradients, with alpha/beta power greatest in deep layers and gamma power greatest in superficial layers^12^. However, interpretations of laminar origins based on the power of oscillatory components in FP require caution, because spatial peaks in FP do not necessarily correspond to local current generators and are susceptible to volume conduction^21,27^. In macaque V1, for example, alpha-band CSD activity is often strongest in deep layers^28,29^, which may relate to the exceptionally thick and complex laminar architecture of layer 4 in primate V1. Whereas alpha-band CSD has thus been characterized in V1, spectrolaminar studies of other macaque areas have focused primarily on FP power^12^, leaving the laminar origin of alpha-band currents in areas such as V4 an open question. Notably, laminar recordings in humans localized alpha-band CSD to Sg layers of parietal, temporal and occipital cortices^25^, suggesting that Sg alpha generators are present in other cortical areas as well. Together, these observations indicate that laminar patterns of oscillatory generators need not be uniform across cortex, and that inferior temporal cortex may differ from V1 in the distribution of circuit elements supporting alpha-band activity.

The phase- and polarity-preserving framework used here is not specific to the alpha band. It has been applied to beta- and gamma-band activity in macaque auditory cortex^18^, demonstrating that spatial phase patterns can be reliably assessed whenever oscillatory components are present. Although high-gamma activity above ~60 Hz is often treated as a broadband shift without phase, identifiable oscillatory components within this range can be analyzed using the same spatial-phase approach.

Since CSD is computed along a single spatial dimension of linearly arrayed channels, it does not capture components that are oriented perpendicular to the recording probe^30^. Horizontal FP gradients, likely more prominent in deep layers^20^, could therefore be underestimated. If such gradients were present, they would introduce variability in alpha-FP envelope amplitude, leading to an equal distribution of amplified and attenuated signals in deep layers. Contrary to this expectation, amplification of alpha-FP in deep layers appeared consistently across all recordings. Volume conductor models reproduced the counter-phasic FP pattern in superficial layers but failed to account for the deep-layer amplification. Since these models are constrained to local CSD, the observed increases likely reflect contributions from non-local activity^30^, consistent with spatially uniform alpha-FP phase patterns that lack polarity shifts in deep layers^19,31,32^. This interpretation is also consistent with prior volume conductor modeling in macaque auditory cortex, in which infragranular FP were the least explained by local currents and were strongly influenced by supragranular activity^2^.

Several limitations of the present study should be considered. First, recordings were obtained from sparsely clustered penetrations within a restricted subregion of the lower bank of the STS in three animals; whether the same laminar organization holds across the functionally heterogeneous subdivisions of inferior temporal cortex, or in other association areas, remains to be tested. Second, analyses were restricted to the pre-stimulus window preceding the first static image of each trial, when alpha-band amplitude was elevated and its phase could be estimated reliably; alpha dynamics during later stimulus periods and in other behavioral states were not examined. Third, the volume conductor model assumes a homogeneous, isotropic medium with a single horizontally spread parameter per penetration and is constrained to the CSD sampled along one axis by the linear array, so that current components oriented perpendicular to the probe or generated outside the sampled column are not represented. Accordingly, while our results suggest that the deep-layer alpha-FP amplitude reflects non-local contributions, they do not identify the origin of these contributions, which could include neighboring cortical regions or more distant generators. Finally, the present analyses are correlational and do not establish the cellular and circuit mechanisms, such as the specific contributions of layer 2/3 pyramidal neurons or of thalamocortical inputs, that give rise to the Sg dipoles.

We conclude that topographic envelope amplitudes can obscure the positions of neuronal generators when attributing the origins of electrical signals. This limitation can apply to both evoked and oscillatory components. Therefore, source localization should incorporate raw signal features, including phase and polarity, to improve topographic specificity. Our findings underscore the importance of phase and polarity in localizing the sources of neuronal oscillations, revealing Sg dipoles as the dominant local origin of alpha rhythms in the sampled region of macaque inferior temporal cortex. More broadly, our findings emphasize that accurate source localization benefits from phase- and polarity-preserving analyses of FP and related neuroelectric signals.

## Methods

### Subjects

Three animals (*Macaca mulatta*, one female) were habituated to a custom-designed primate chair and trained to perform an audiovisual oddball task^19^. After completing training, subjects were implanted with intracranial recording chambers (bilaterally in one and unilaterally over the right hemisphere, in two subjects) as well as an anterior and posterior headpost. Recording chambers were positioned over the lower bank of the STS so that electrodes could be advanced along an axis orthogonal to the cortical surface of the inferior temporal cortex. Electrophysiological recordings commenced after recovery from the implantation procedure. Macaques were sourced from a USDA-licensed commercial vendor. All experimental protocols were approved by the Institutional Animal Care and Use Committee of the Nathan Kline Institute and conducted in compliance with the Guide for the Care and Use of Laboratory Animals (National Research Council of the National Academies).

### Audiovisual task

Subjects initiated the audiovisual task by pulling a lever on their chair. Each trial began with a static image of a monkey face, during which subjects maintained their gaze within a rectangular fixation window centered on the static image (17.8° and 11.4° of visual angle along the horizontal and vertical meridians, respectively^19^). Stimulus delivery and behavioral tracking were controlled with Experiment Builder (SR Research). Gaze position was monitored with an infrared eye tracker (EyeLink 1000, SR Research). This was followed by a sequence of identical non-target stimuli consisting of 500 ms movie clips of conspecific vocalizations presented either visually alone (silent), bimodally (with vocal sounds), or auditory-only (vocal sounds without video). Stimuli were interleaved with periods of randomized duration (600, 750, 900, 1050 or 1200 ms) displaying the static image without sound. After a randomly selected sequence of 3-6 non-target stimuli, an oddball stimulus appeared, serving as the behavioral target; subjects were required to release the lever in response to receive a reward. During recording sessions, monkeys responded to 91-98% of targets and fewer than 3% of non-targets^19^. Each block consisted of 90 trials, and subjects completed multiple blocks daily, with electrodes repositioned between those blocks. In this study, analyses focused on recordings from inferior temporal cortex in the time window surrounding the onset of the first static image in each trial.

The first static image in each trial is preceded by trial initiation (lever pull) and a stimulus-free baseline, providing a clean pre-stimulus window in which ongoing alpha activity can be isolated without contamination from preceding visual transients. Subsequent static image periods were excluded for three reasons. First, they are interleaved with the 500-ms non-target movie clips, so the FP surrounding those periods is contaminated by the offset of the preceding stimulus and the onset of the next. Second, their randomized durations introduce variability in the alignment of ongoing rhythms across trials. Third, alpha-band power decreases immediately after each onset response and then gradually increases, producing an apparent slow entrainment to the rhythm of stimulus repetition; because the inter-stimulus intervals are randomized, the relative phase of this slow modulation and the alpha-band rhythm varies across successive images. Including these periods would therefore reduce the signal-to-noise ratio of alpha phase and polarity estimates. Restricting the analysis to the first static image ensured that alpha-band amplitude was elevated and stable across trials, providing the most reliable window for assessing the laminar structure of alpha-band phase.

### Electrophysiological recordings

We used Plexon U-probes (models equivalent to PLX-UP-24-25SE(200)-(420-100)(0)-720-Pc) with 23 linearly arranged electrode channels spaced at 200 μm intervals. A syringe needle immersed in saline within the chamber served as the reference electrode. Neural signals were initially amplified by a preamplifier (x10, bandwidth < 10 kHz), further amplified (x500), and then separated into FP (0.1-500 Hz) and MUA (0.5-5 kHz). MUA signals underwent additional bandpass filtering (0.5-3 kHz) and rectification. Both FP and MUA were sampled at 2 kHz with 16- and 12-bit precision, respectively. Neural data were acquired with a recording system from Neurotrack KFT (Budapest, Hungary) and digitized using LabVIEW (National Instruments).

Electrodes were first positioned in the auditory cortex and then advanced deeper in 3-4 mm increments. Animals performed blocks of the audiovisual task at each depth. After 2-4 advancement steps, the electrodes reached the inferior temporal cortex in the lower bank of the STS, where a total of 30 recordings were obtained across 3 animals. The recording location was identified as part of the inferior temporal cortex by consistent face responses in MUA, FP and CSD, and penetration sites were confirmed histologically in one animal^19^. All penetrations targeted this same subregion; recordings were obtained from sparsely clustered penetrations within this restricted region rather than from broad sampling across inferior temporal cortex. The approximate stereotaxic range of the penetrations was 0 to +20 mm in the anterior-posterior (AP) direction and 20-30 mm in the medial-lateral (ML) direction.

### Data analysis

Continuous FP and MUA recordings were segmented into epoch windows spanning [−2000, 2000] ms relative to the onset of static images. Epoched signals were averaged across trials to obtain mean waveforms for each channel. To normalize baseline activity, the mean value of the 50 ms period preceding stimulus onset was subtracted from each waveform. The first positive peak in the waveform of the most superficial channel was identified as the P1 component. The FP amplitudes at the P1 peak timing were extracted across all channels.

To compare patterns across recordings, amplitude profiles were normalized by the root mean square (RMS) of the distribution at each site and aligned to the depth of P1 inversion (defined below). Current source density (CSD) was computed by approximating the second-order spatial derivative of FP across three adjacent electrode channels^20,33^.

The P1 inversion was defined as the cortical depth at which the polarity of the P1 reverses from positive to negative with increasing depth. After baseline correction, polarity was defined relative to the pre-stimulus baseline, and the P1 and its peak timing were identified from the positive peak on channels above the inversion. Around the inversion depth, peak amplitudes become small and the apparent peak timing can shift slightly owing to contributions from other FP components^27^. To obtain a consistent quantitative estimate, we therefore evaluated the FP amplitude at the P1 peak timing derived from the Sg channels and defined the P1 inversion as the depth of the interpolated zero-crossing of this amplitude profile. Channels below the inversion exhibited negative peaks at approximately the same latency, confirming that the zero-crossing corresponds to the polarity reversal of the P1 generator. The depth obtained from this zero-crossing matched the sink-source transition in the CSD at the same latency, providing an independent physiological validation of the inversion depth.

Laminar boundaries were assigned from the stimulus-evoked laminar profile following established CSD-based procedures^21^. The Gr layer was identified by the earliest stimulus-evoked current sink, co-localized with the strongest MUA. The Sg-Gr and Gr-Ig borders were then defined relative to this Gr sink and the depth of the P1 inversion, such that the borders shown in the figures (horizontal dashed lines) correspond to physiologically defined features of the laminar response.

FP and CSD signals from all channels within the [−1000, 1000] ms time window relative to static image onset were decomposed into spectrotemporal components using complex Morlet wavelets (1-256 Hz, 0.1 octave steps, sampled every 1 ms). The wavelet transforms (WT) yielded complex-valued outputs, from which trial-averaged absolute values were computed to derive spectrotemporal amplitude profiles. Amplitude spectra were calculated by averaging components within the [−400 −100] ms pre-stimulus window. For wavelet-based analyses (wavelet amplitudes and wavelet-isolated alpha), windows of equal duration before and after stimulus onset were used; for the mean responses shown in Fig. 1a-c, the pre-stimulus period is trimmed because the raw signals are flat prior to the derivation of analytic representations.

We used complex Morlet wavelets because they provide a unified time-frequency decomposition across the full 1-256 Hz range with adaptive, frequency-dependent temporal resolution^20,34^. This allowed us to isolate the narrowband alpha component and to characterize broadband visual-onset responses within the same analytical framework, without preselecting filter bands or performing separate Hilbert transforms for each frequency. For narrowband signals such as alpha, the wavelet and Hilbert analytic representations of phase and amplitude are mathematically equivalent^22^, so this approach preserves phase fidelity. Fourier and multi-taper methods trade temporal resolution for spectral precision and are therefore less suited to resolving trial-wise temporal dynamics, particularly at higher frequencies. The 0.1-octave wavelet spacing ensures consistent resolution per octave across the wide frequency range examined, which is why wavelet spectra are displayed on a logarithmic frequency axis.

In addition to wavelet transforms, we performed Fourier analysis in the form of an STFT to show the equivalence of the results and the practical differences between the two approaches, namely the ease of identifying frequency bands in the low-frequency range with the wavelet transform and the excessive calculation of redundant coefficients in the high-frequency range with the Fourier transform. FP and CSD were downsampled from 2000 Hz to 512 Hz (MATLAB function resample). For each time bin (steps of approximately 1.95 ms), the Fourier transform of the 512 time points (1 s) centered on the bin was calculated with the fast Fourier transform (MATLAB function fft), yielding a spectrum from 0 to 256 Hz in steps of exactly 1 Hz; the second half of the coefficients, representing negative frequency components, was discarded. Amplitude spectra were calculated by averaging the absolute values of the coefficients from −400 to −100 ms. Because this procedure retains a 1-Hz frequency resolution, alpha-band peaks remain distinguishable in the Fourier domain (Supplementary Figs. 2 and 3e-h), although low-frequency bands occupy a narrow region of the linear frequency axis. Wavelet transforms are nonetheless preferable for signals with dynamic temporal structure, and Fourier analysis assumes that the signal is stationary within the analysis window.

To isolate alpha-band activity in FP and CSD, WT components from 6.9-13.8 Hz were summed across each trial to generate analytic signals for all channels. The absolute value of these analytic signals was used to compute the envelope of alpha-band activity. In each trial, the peak envelope timing within the [−400 −100] ms window was identified, and the corresponding envelope amplitude pattern across channels was extracted. These patterns were averaged across trials for each site, normalized by their peak values, and aligned to the depth of P1 inversion to visualize the mean distribution of envelope amplitudes across sites.

To assess phase relationships of alpha-band signals across channels, the real component of the analytic signals, equivalent to bandpass-filtered FP, was extracted. Phase comparisons were quantified using the cross-correlation coefficients (xCC) of signal amplitudes between channels at each time point. The channel with the largest envelope amplitude below the P1 inversion depth served as the reference for computing correlations. xCC patterns at the peak envelope timing were aligned to the P1 inversion depth to characterize the mean distribution of phase relationships across sites.

### Volume conductor model

To estimate the alpha-FP generated by local alpha-CSD, we applied the volume conductor model:

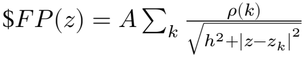 from −500 to 500 ms, yielding the model-derived volume-conducted FP (vcFP). Cross-correlation coefficients (xCC) between the recorded and modeled FP were calculated as the normalized inner product

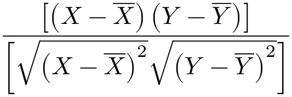

The parameter *h*, representing the horizontal spread of current sources around the electrode probe^20^, was optimized individually for each penetration to maximize the xCC. The resulting vcFP is thus considered the potential FP generated by the CSD that underlies the originally recorded FP.

### Statistics

To estimate mean curves across sites, simultaneous 95% two-tailed confidence bands were calculated using bootstrap resampling (1,000 iterations)^35^. Cross-correlation coefficients of signal amplitudes between channels across trials were tested against the null-hypothesis of zero correlation using a t-test.

### Software

All analyses were performed in MATLAB (version R2013b; MathWorks). The Morlet wavelet transform was implemented with custom code based on Torrence and Compo^34^ and adapted to the data structure of the electrophysiological recording system^20^. Confidence bands were computed with the MATLAB function bootstrp. The MATLAB script “basewave” that underlies these analyses has been deposited on Zenodo (see Data Availability).

## Declarations

## Data availability

The datasets used and/or analyzed during the current study are available on Zenodo. The analysis code is available in the same repository (https://doi.org/10.5281/zenodo.23200911).

## Funding

This work was supported by the National Institutes of Health (NIH) grants RF1 NS133972, R01 DC019979 (Y.K.), and P50 MH109429 (R.H.).

## Competing interests

The authors declare no competing interests.

## Acknowledgements

We would like to thank Chase Mackey, Annie Barczak and Ali Karimi for their feedback on this manuscript.

## Supplementary Information

**Supplementary Fig. 1.**
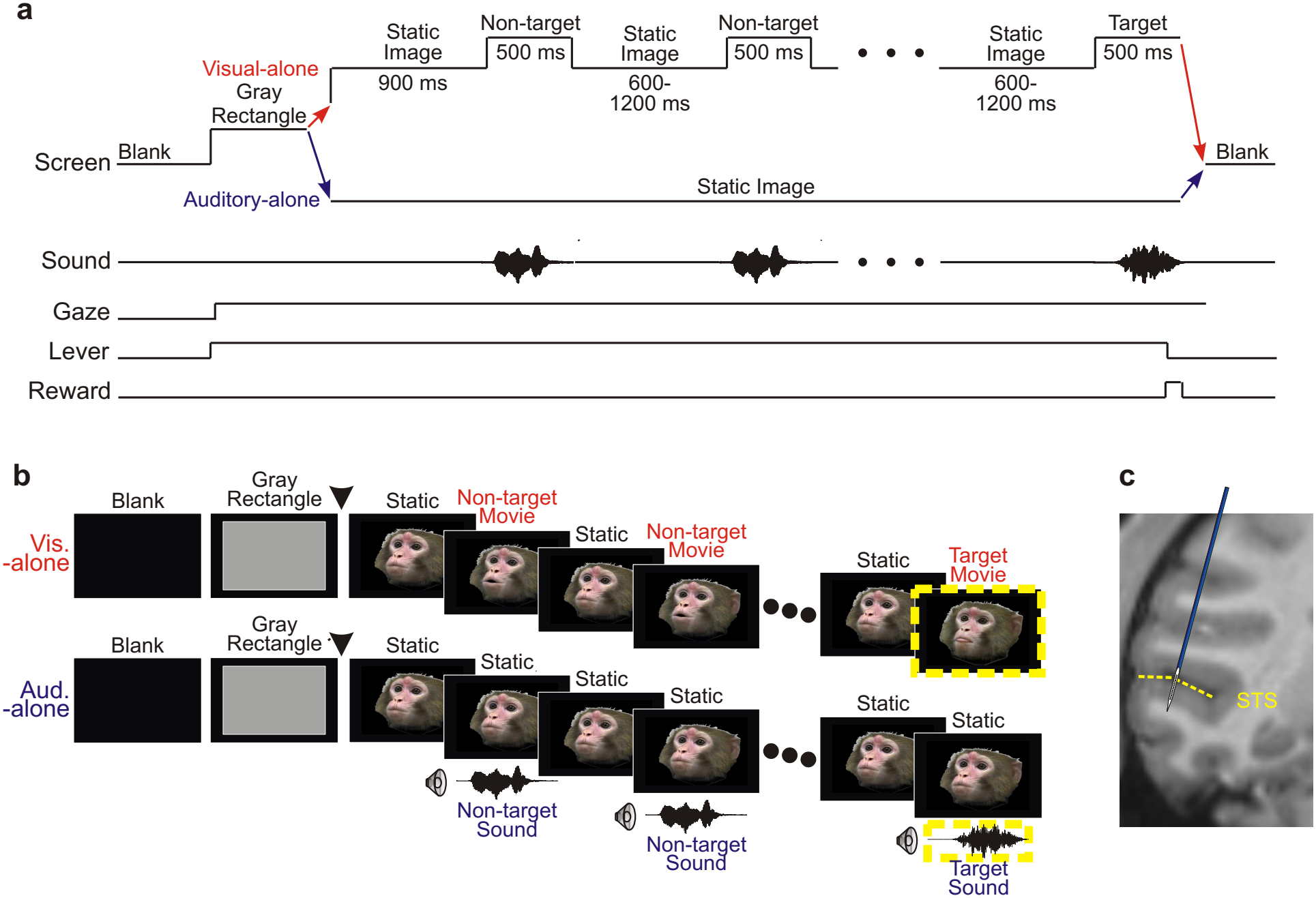
Audiovisual task with laminar recording in temporal cortex. (**a**) Event sequences for auditory-alone, visual-alone and bimodal trials. In bimodal trials, the auditory stimulus is presented during the non-target visual stimulus period. Between non-target stimuli, the static image period is jittered from 600–1200 ms. Trials are initiated by a voluntary lever pull. There are 3–6 stimulus repetitions within a trial; the target movie is shown only at the end of each trial. When subject gaze averts from the screen or the lever is released, the trial is aborted. (**b**) Sequence of visual (top) and auditory (bottom) stimuli presented in the single modality trials (i.e., visual-alone and auditory-alone). The target stimuli could be one of 8 sets selected randomly between trials. In the present study, analyses focused on the periods prior to and following the onset of the first static image in the trial sequence (arrowheads) before non-target stimuli. (**c**) Anatomical image of the macaque brain showing the 23-channel linear array placement in the left hemisphere. The coronal image segment depicts the superior temporal sulcus (STS), with yellow dots marking the sulcus.

**Supplementary Fig. 2.**
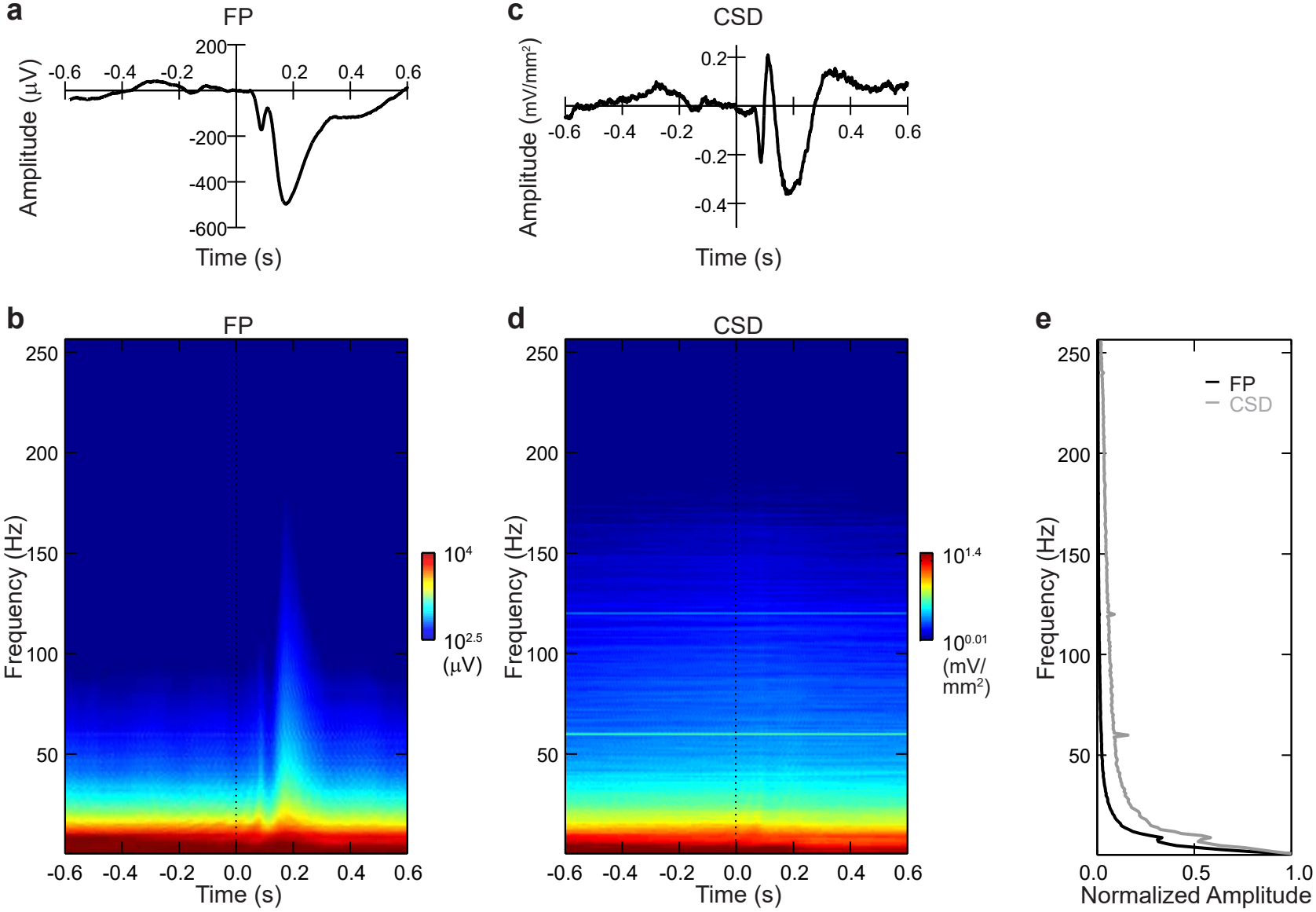
Fourier-based time–frequency analysis of the signals in Fig. 1d–f. (**a**) Mean FP waveform for the channel shown in Fig. 1d. (**b**) Short-time Fourier transform (STFT) of the FP (1-s windows, 1-Hz resolution), plotted on a linear frequency axis; the color scale is logarithmic. (**c, d**) Same as (**a, b**) for the CSD of the same channel (Fig. 1e). (**e**) Normalized amplitude spectra of FP and CSD averaged from −400 to −100 ms, on a linear frequency axis (compare Fig. 1f). The alpha-band peak remains distinguishable, although low frequencies occupy a narrow portion of the linear axis. The stimulus was presented at time 0 (vertical dotted line).

**Supplementary Fig. 3.**
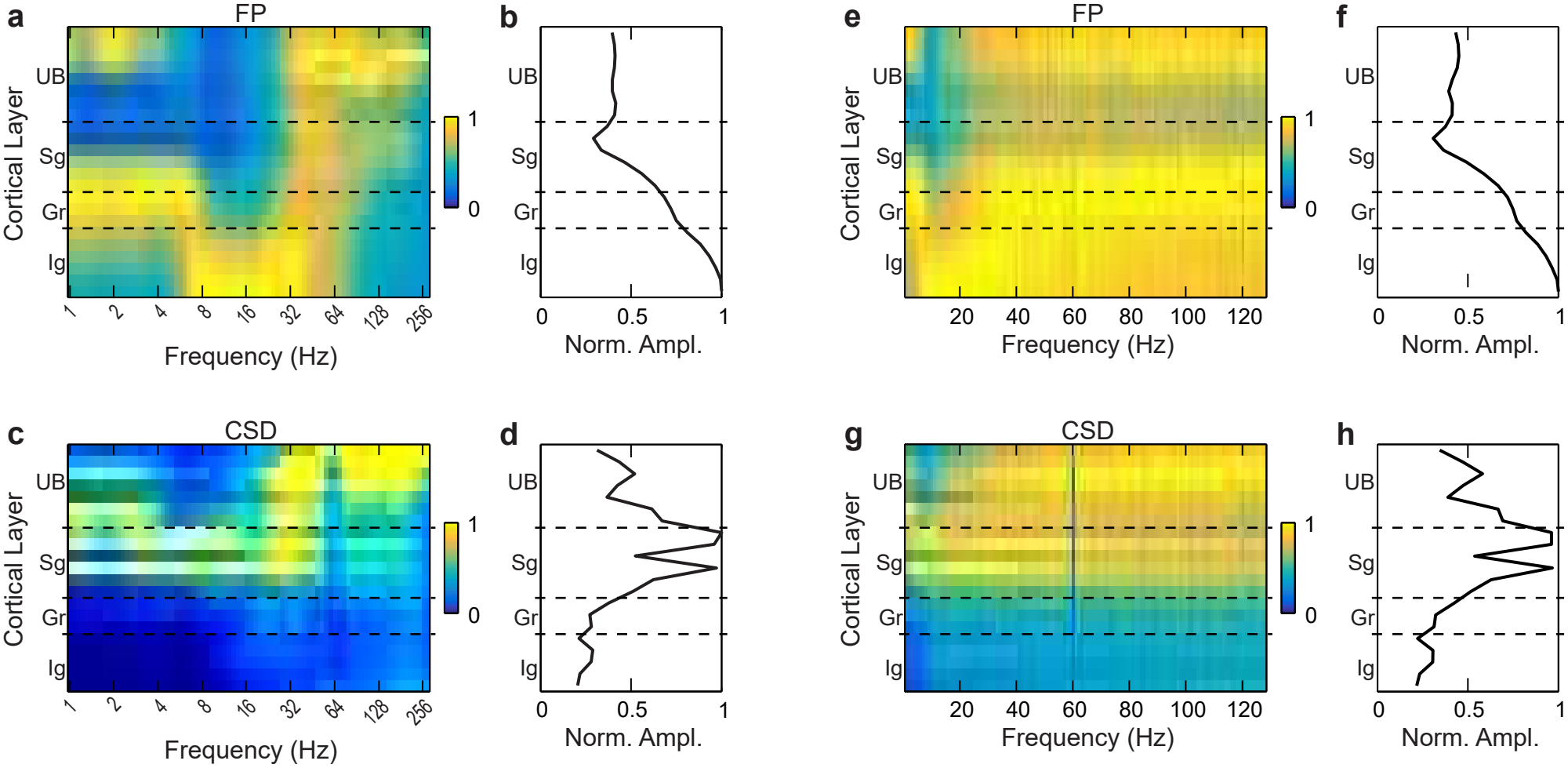
Spectrolaminar profile of FP and CSD prior to visual stimulus onset. **(a)** Spectrolaminar FP profile prior to visual stimulus presentation (−250 ms). **(b)** Laminar distribution of FP alpha band (8−12 Hz). **(c)** The spectrolaminar CSD profile reveals the clustering of alpha band activity in the supragranular layer. **(d)** Laminar distribution of CSD alpha band. **(e−h)** Same as (**a−d**), computed with the short-time Fourier transform (STFT). Note that the frequencies in (**a**) and (**c**) are plotted in logarithmic scale since the wavelet transform was used, whereas the frequencies in (**e**) and (**g**) are plotted in linear scale.

**Supplementary Fig. 4.**
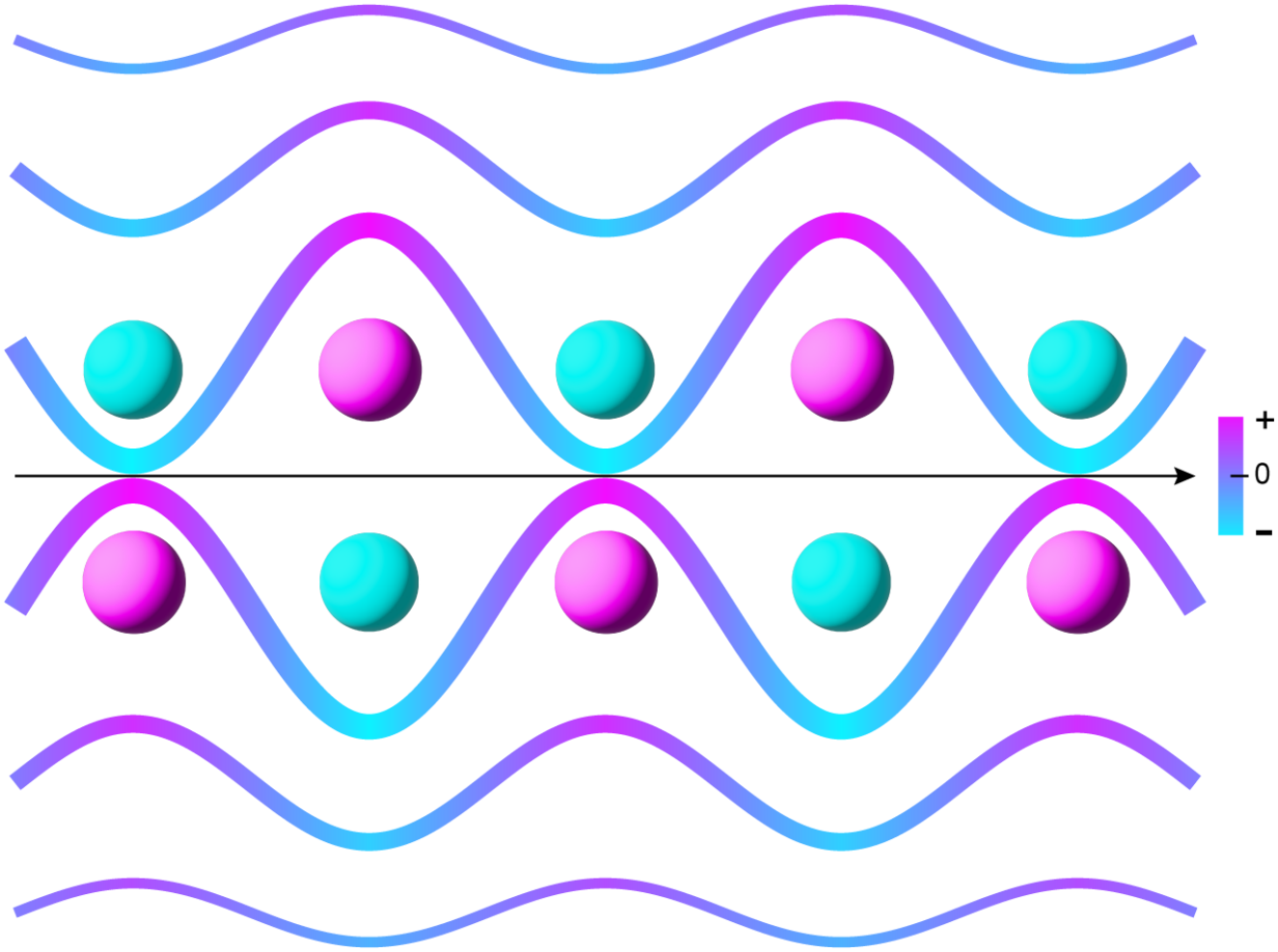
Schematic illustration of field potentials generated by a neural dipole. Time course of an oscillatory dipole (dots) and the resultant field potentials (lines). At any timepoint, field potentials above and below the midpoint remain opposite in polarity and counter-phasic to each other.

## Notes

https://doi.org/10.5281/zenodo.23200911

### Competing Interest Statement

The authors have declared no competing interest.

